# An antibacterial drug sustains antiviral immune responses through Tlr3 signaling

**DOI:** 10.64898/2026.12.15.774343

**Authors:** Hannah J Young, Nicholas W Hubbard, Noah M Bressler, Andrew J Janik, Minna Roh-Johnson, Nels C Elde

## Abstract

High throughput drug screens play a vital role for discovering immune modulatory compounds but are typically performed in cultured cells that lack the complexity of whole animals. To better capture the complexity of infection biology with mucosal barriers, diverse cell types, and immune effectors in high-throughput screens of small molecules, we engineered zebrafish to express GFP in response to interferon signaling. Our screen of the Prestwick Chemical Library identified the quaternary ammonium cation, dequalinium chloride (DEQ) as a potent activator of systemic immunity as judged by extensive GFP signal in various tissues. Larvae treated with DEQ sustained elevated levels of interferon stimulated gene expression for three days following treatment, in contrast to the stimulation of pattern recognition receptors with known agonists that induce transcriptional responses that resolve around 12 hours. Pre-treatment with DEQ reduces zebrafish picornavirus 1 levels in larval zebrafish through canonical Janus Kinase – Signal Transducers and Activation of Transcription (JAK-STAT) signaling. The interferon response induced by DEQ depends on toll-like receptor 3 (TLR3), TIR domain-containing adaptor-inducing interferon-β (Trif), and Tank binding kinase (Tbk) 1. Muted immune responses in cells lacking mitochondrial nucleic acids suggest that DEQ induces release of mitochondrial double-stranded RNA from damaged cells following DEQ treatment. These results highlight the value of organism-based drug screens and suggest an intriguing link between antibacterial compounds and mitochondrial based immune responses for extended courses of antiviral immune stimulation.

## Introduction

Host defense against invading viruses requires an orchestrated cascade of pathogen sensing and immune signaling. Viruses are sensed by host proteins known as pattern recognition receptors (PRRs) [1]. In addition to recognizing viral nucleic acids known as pathogen associated molecular patterns (PAMPs) [2], cells also respond to host damage associated molecular patterns (DAMPs) that activate interferon signaling as a vital component of cell-autonomous immunity [3]. DAMPs are produced by various cell damage and stress triggers, including injury, exposure to chemicals, or infection. Interestingly, mitochondria are the source of many DAMPs, including DNA, reactive oxygen species, and cytochrome C [4]. During virus infection, host DAMPs are also released and sensed by PRRs, potentiating the interferon response and contributing to pathogen clearance. Discovering small molecules that stimulate host interferon signaling by mimicking PAMPs or generating DAMPs can provide tools to advance the field and might contribute to new therapeutic strategies.

Although interferon signaling has been extensively studied in mammals for several decades, the interferon system is an ancient arm of antiviral immunity, originating in the last common ancestor of jawed vertebrates around 450 million years ago [5]. Interferon stimulated genes (ISGs) are comprised of a diverse set of hundreds of shared and unique host defense functions. Roughly 40% of fish ISGs have no human ortholog [6], suggesting there are lineage specific antiviral effectors yet to be studied among the scores of genes that existed in the last common ancestors of mammals and fish.

Many high throughput drug screens identified compounds that can robustly activate the interferon response [7–9]. Interferon activating compounds are increasingly recognized for the potential to be broad acting antiviral and anticancer therapeutics. A major caveat is that some of these compounds were discovered in screens using homogeneous immortalized cell lines with impaired innate immune signaling and necessarily lacking the complexity of whole organism physiology [10]. For example, animals deploy additional immunological defenses, such as mucosal barriers containing antimicrobial compounds that can prevent pathogens from invading cells[11].

To overcome these limitations, we developed a high throughput drug screen using larval zebrafish to identify compounds that stimulate ISG expression. Among a group of candidate immune modulators, we identified Dequalinium chloride (DEQ) as a highly potent immune activator, which reduces virus levels in zebrafish. We found that this immune response depends on a TRIF and TBK1 mediated pathway involving TLR3, which may respond to the production of DEQ induced DAMPs from disrupted mitochondria. These findings establish larval zebrafish as a versatile model for *in vivo* discovery of immune activating compounds and reveal a bridge between the antibacterial DEQ and enhanced antiviral innate immunity.

## Results

### A live zebrafish drug screen for identifying activators the type 1 interferon response

To visualize activation of the type 1 interferon responses, we genetically engineered zebrafish to express GFP in response to immune activation (Figure 1A). Building from success engineering GFP under the control of the *isg15* promoter, an interferon-stimulated gene (ISG) that is strongly induced in response to type 1 interferon activation, in a previous study[12], we replaced the *cmlc2*:GFP with a *crystallin:*mCherry construct. This modification reduced background GFP levels to enable scoring animals for GFP expression in drug screens. We transferred 6 days post fertilization (dpf) animals containing the transgene to 96-well plates. On each plate, we used DMSO and R848, a TLR7 agonist [13], as negative controls and positive controls, respectively. DMSO does not induce an ISG response, while R848 robustly induces an ISG response as observed by GFP expression (Figure 1B-C).

**Figure 1.**
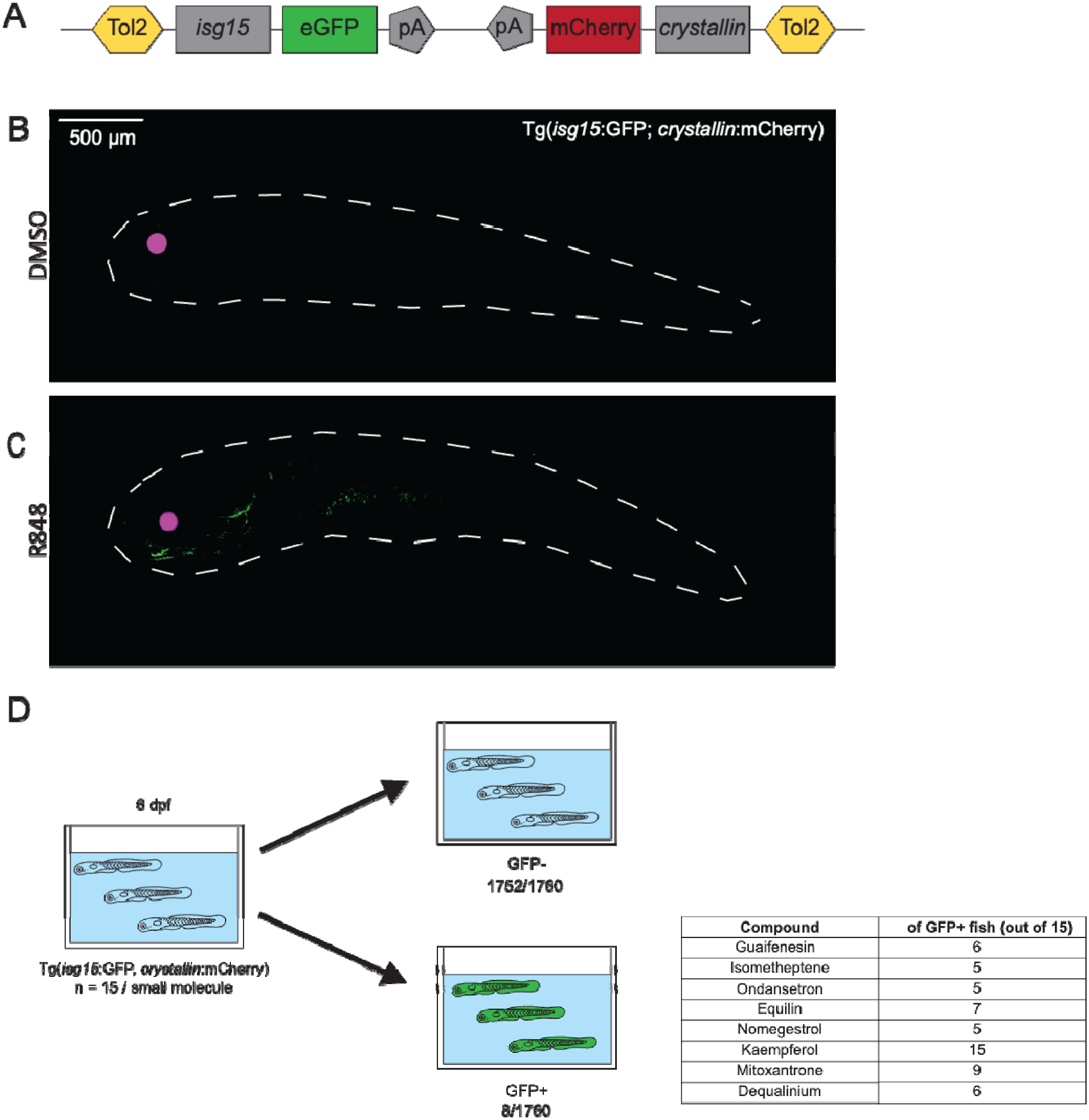
Development of a high-throughput screen for interferon activators in zebrafish. **(A)** Schematic of the Tol2 plasmid injected into one-cell stage zebrafish embryos to generate the Tg(*isg15*:GFP; *crystallin*:mCherry) line **(B)** A 7 dpf Tg(*isg15*:GFP; *crystallin*:mCherry) larvae treated with 1% DMSO in HEPES-E3, as the negative control. **(C)** A 7 dpf Tg(*isg15*:GFP; *crystallin*:mCherry) larvae treated with 10 µM R848 in HEPES-E3, as the positive control. Fish were live imaged using a ZEISS LSM 980 24 hpt. Scale bar is 500 µm. Representative image from three biological replicates. **(D)** Screen schematic. See Methods for additional details. The eight positive hits from the screen are listed in the table along with the number of fish that were GFP+ out of 15 from the initial screen.

We screened the Prestwick Chemical library, which contains 1760 FDA approved and EMA approved compounds. Each compound was tested in 15 fish, in 3 independent wells (5 fish/well, 3 wells/compound). We identified positive hits as compounds that induced GFP expression in 6/15 fish and in at least 1 fish/well, to reduce false positives (Figure 1D).

After treating 26,400 zebrafish, we identified eight compounds as potential hits (Table 1). To validate these candidates, we treated animals with each individual compound and performed reverse transcription quantitative PCR (RT-qPCR) for two ISGs, *isg15* and MX dynamin like GTPase 1 (*mxa*). Six compounds were not validated by qPCR, nor did they induce GFP expression in Tg(*isg15*:GFP, *crystallin*:mCherry) fish when tested individually (Table 1). There was one false positive, Kaempferol, that was not validated by qPCR but showed fluorescence in fish lacking the *isg15*:GFP transgene in the 488 nm channel (Figure S1A). Upon further investigation, we found that Kaempferol is excited by the 488 nm laser.

**Table 1.** Positive hits identified from the initial screen.

| **Compound** | **Medication** | **Indication** | **Mechanism of action** | **# of GFP+ fish (out of 15)** | **GFP localization** | **Validated by qPCR** |
|---|---|---|---|---|---|---|
| Guaifenesin | Mucinex | Congestion | Expectorant | 6 | Gut | No |
| Isometheptene | Midrin | Migraines | Vasoconstrictor | 5 | Gut, skin | No |
| Ondansetron hydrochloride | Zofran | Anti-nausea | Serotonin 5-HT3 receptor antagonist | 5 | Gut | No |
| Equilin | Premarin | Hormone replacement therapy | Binds to estrogen receptor | 7 | Gut, skin | No |
| Nomegestrol acetate | Lutenyl, Zoely | Birth control | Binds to progesterone receptors | 5 | Gut | No |
| Kaempferol | Dietary flavonoid | Not FDA approved | Antioxidant | 15 | Pseudobranch | No |
| Mitoxantrone dihydrochloride | Novantrone | Chemotherapeutic | Type 2 topoisomerase inhibitor | 9 | Gut, skin | Yes |
| Dequalinium dichloride | Fluomizin | Anti-microbial | Perturbs bacterial function (cell permeability, ATP synthesis) | 6 | Skin, head | Yes |

Two compounds were validated by qPCR, Mitoxantrone dihydrochloride and Dequalinium chloride (DEQ). Mitoxantrone is a chemotherapeutic drug within the class of anthracenediones that prevents cell growth by intercalating DNA and inhibiting topoisomerase [14]. A previous cell culture screen identified idarubicin, a chemotherapeutic in the class of anthracyclines, similar to anthracenediones, as an enhancer of type 1 interferon signaling [8]. Follow up studies demonstrated that anthracyclines can induce interferon signaling in a cGAS-STING dependent manner [15,16]. Additionally, mitoxantrone did not reduce Zebrafish picornavirus 1 levels (ZfPV1) in larval zebrafish, suggesting it is not an antiviral small molecule in the context of a whole animal (Figure S1B). For these reasons, we did not pursue mitoxantrone further and instead pursued DEQ as a novel and potent activator of the type 1 interferon response.

### DEQ strongly induces expression of interferon stimulated genes

DEQ is an antiseptic used to treat local bacterial infections [17,18] by disrupting bacteria cell permeability, denaturing proteins, and precipitating nucleic acids (Figure 2A) [19]. DEQ treatment induced systemic GFP expression throughout zebrafish (Figure 2B). However, we observed specific localization of GFP to the head, gut, and neuromasts (Figure 2B’), which suggests that these tissues are especially sensitive to DEQ. Animals treated with DEQ displayed 25–50-fold increases of *isg15* and *mxa* expression (Figure 2C-D). ISG induction was dose dependent, however concentrations above 10 µM were lethal to larval zebrafish. From these data, DEQ was deemed to be a potent activator of the interferon response.

**Figure 2.**
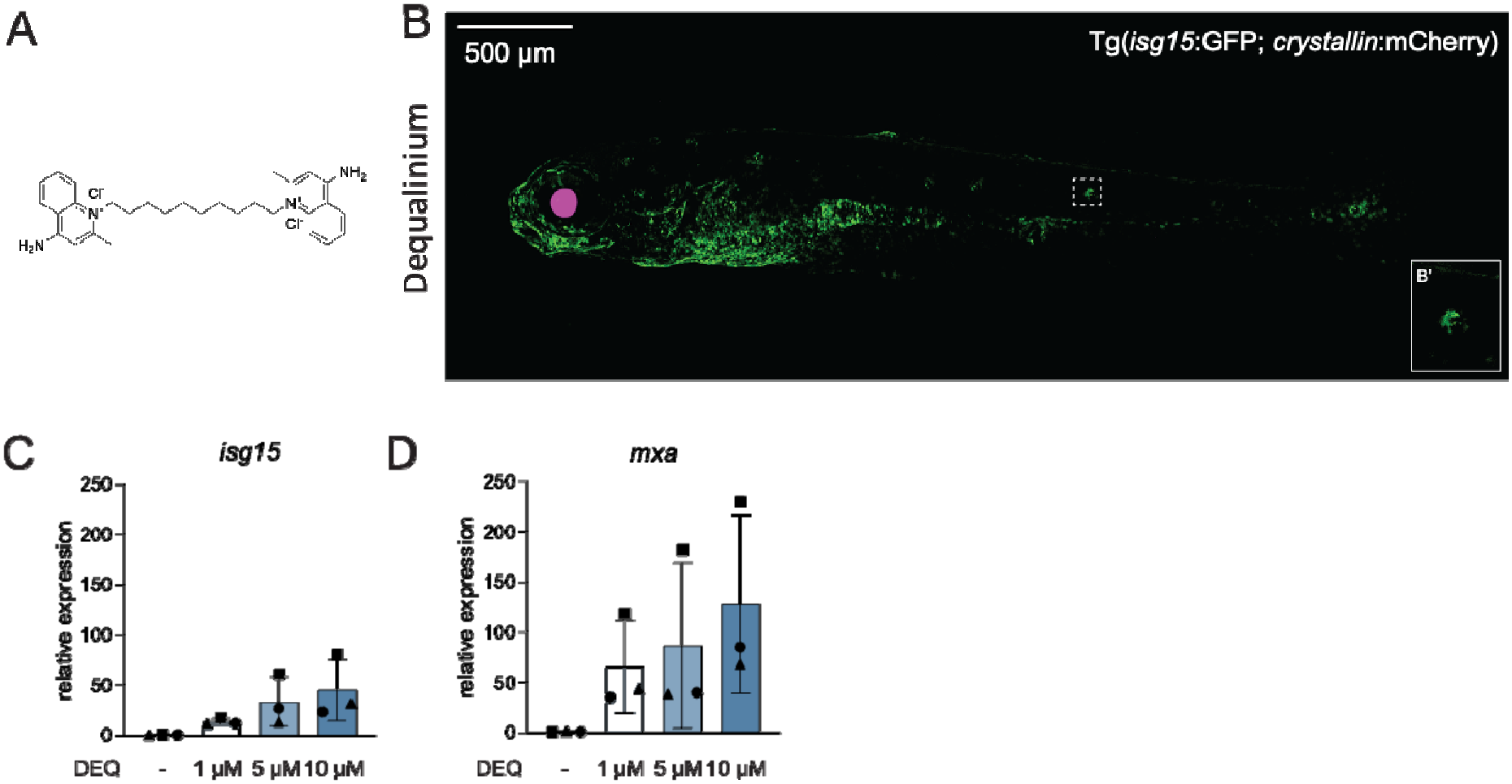
Dequalinium chloride is a potent interferon activator. **(A)** The chemical structure of Dequalinium chloride. Image made in ChemDraw. **(B)** 7 dpf Tg(*isg15*:GFP; *crystallin*:mCherry) larvae treated with 10 µM DEQ in HEPES-E3. Fish were live imaged using a ZEISS LSM 980 at 24 hpt (7 dpf). Scale bar is 500 µm. Representative image from 3 biological replicates. **(B’)** Higher-magnification view of region in **(B) (C, D)** Relative expression of two ISGs, *isg15* **(C)** and *mxa* **(D)** from 7 dpf zebrafish treated with DMSO or varying concentrations of DEQ for 24 hours. Relative expression was calculated using the 2^-ΔΔCt^ method and the housekeeping gene *eef1a1l1* was used as the control. Each dot represents a pool of 15 larvae as one of three biological replicates. The data are shown as the mean ± standard deviation.

### DEQ induces a delayed and prolonged innate immune response

To determine the kinetics of the immune response induced by DEQ, we performed a time course experiment measuring expression of the ISGs, *isg15* and *mxa*. Because R848 is an immune agonist that directly binds and activates TLR7 [20], it induced a rapid ISG response peaking at 12 hpt and resolved by 48 hpt (Figure 3A-B, S2A-B). In contrast, DEQ induced a delayed ISG response, with expression of both *isg15* and *mxa* reaching peak expression at 48 hpt and then declining by 72 hpt. Compared to the rapid and transient response induced by R848, the delayed peak of DEQ-induced ISG expression is consistent with activation of the innate immune response through an indirect mechanism.

**Figure 3.**
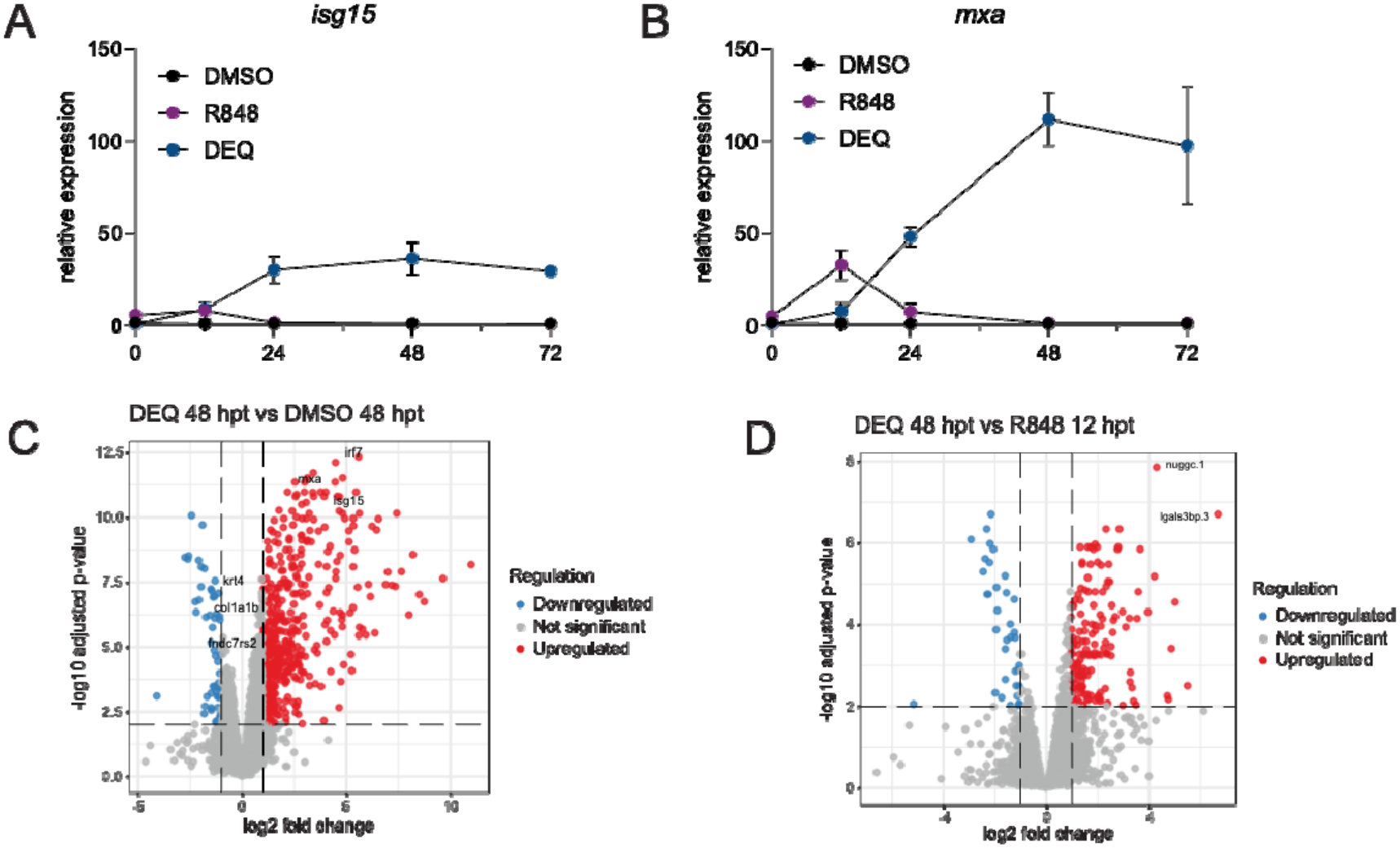
DEQ induces a delayed and sustained interferon response. **(A, B)** Time course experiment in which zebrafish were harvested at 0, 12, 24, 48, and 72 hpt. Relative expression of two ISGs, *isg15* **(A)** and *mxa* **(B)** Relative expression was calculated using the 2^-ΔΔCt^ method and the housekeeping gene *eef1a1l1* was used as the control. Each dot represents the mean of three individual pools of 15 fish. The data are shown as the mean ± standard deviation. **(C)** Volcano plot from a bulk-RNA sequencing experiment comparing differentially expressed genes from DEQ treated fish 48 hpt and DMSO treated fish 48 hpt. **(D)** Volcano plot from a bulk-RNA sequencing experiment comparing differentially expressed genes from DEQ treated fish 48 hpt and R848 treated fish 12 hpt. Differences due to developmental stage were accounted for by first comparing the DEQ 48 hpt and R848 12 hpt treated samples with their respective timepoint control and then performing differential gene expression analysis comparing DEQ 48 hpt and R848 12 hpt samples.

Guided by the time course data, we performed a bulk-RNA sequencing experiment 48 hours after treatment (Figure 3C-D, S3A-C). DEQ induced the differential expression of over 500 genes, most of which were upregulated and as expected, many of these genes were ISGs (Figure 3C). Interestingly, DEQ induced the downregulation of several extracellular matrix genes, *krt4*, *fndc7rs2*, and *col1a1b*.

In addition to DEQ treated zebrafish, we also performed RNA sequencing on R848 treated zebrafish to distinguish differences in transcriptional responses between these immunostimulatory compounds (Figure 3D, S3B). GO term analysis identified several biological processes that were upregulated in the DEQ treated zebrafish compared to the R848 (Figure S3C). In addition to DEQ treatment being associated with small molecule, cation, and metal ion binding, genes associated with NAD+ poly-ADP-ribosyl transferase activity were also enriched, which are associated with DNA damage repair [21]. While R848 and DEQ induce upregulation of many of the same ISGs, DEQ induces a greater magnitude of ISG expression and downregulates genes related to the extracellular matrix. These data suggest that DEQ induces broader cellular changes beyond the canonical interferon response.

### DEQ reduces ZfPV1 levels in zebrafish

Because DEQ induces a robust type 1 interferon response, we hypothesized treating zebrafish with DEQ prior to virus infection would restrict viral replication by upregulating antiviral genes. To test this possibility, we pretreated zebrafish with DEQ for 24 hours and infected them with a natural virus of zebrafish, ZfPV1 (Figure 4A) [12]. DEQ pre-treatment resulted in a significant reduction of ZfPV1 levels as measured by roughly ten-fold reductions in virus genomes compared to controls, indicating that DEQ decreases viral burden (Figure 4B). Interestingly, ZfPV1 infection did not increase *isg15* or *mxa* expression in DEQ-treated fish (Figure 4C-D). These results suggest that DEQ induces a robust innate immune response that limits viral replication.

**Figure 4.**
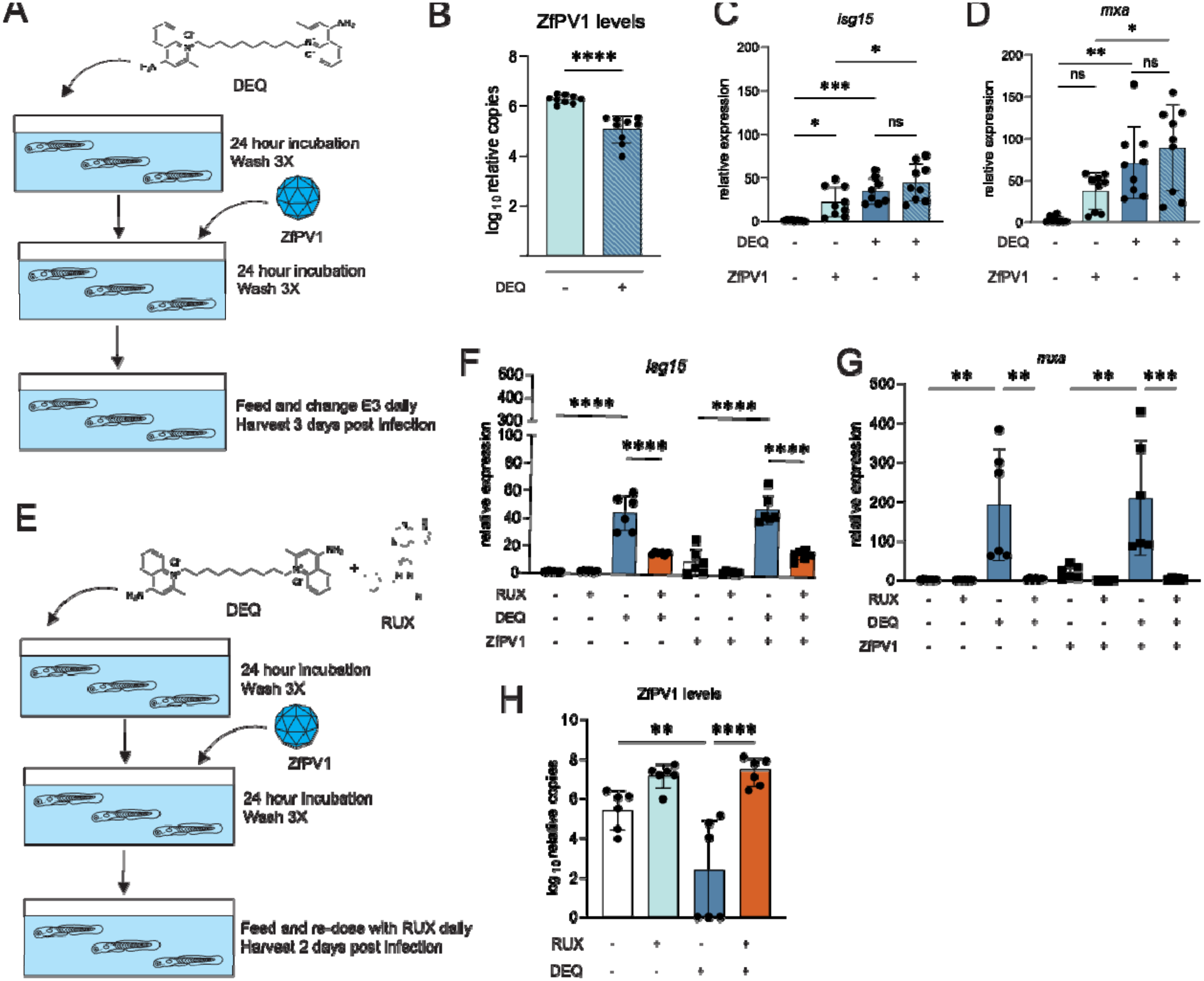
DEQ reduces ZfPV1 levels in larval zebrafish. **(A)** Schematic of infection experiment. See Methods for additional details. **(B)** ZfPV1 levels quantified using a standard curve in RT-qPCR from experiment outlined in Figure 4A. Virus levels are normalized to the housekeeping gene *eef1a1l1*. Each dot is a pool of 15 fish from three independent experiments. The data are shown as the mean ± standard deviation. An unpaired T test was used to determine statistical significance. **(C, D)** Relative expression of two ISGs, *isg15* **(C)** and *mxa* **(D)** Relative expression was calculated using the 2^-ΔΔCt^ method and the housekeeping gene *eef1a1l1* was used as the control. Each dot is a pool of 15 fish from three independent experiments. The data are shown as the mean ± standard deviation. A one-way ANOVA was used to determine statistical significance, and multiple comparisons were corrected for using Tukey’s test. **(E)** Schematic of infection experiment with the addition of a condition Ruxolitinib to inhibit interferon signaling. See Methods for additional details. **(F, G)** Relative expression of two ISGs, *isg15* **(F)** and *mxa* **(G)** Each dot is a pool of 15 fish from two independent experiments. **(H)** ZfPV1 levels quantified using a standard curve in RT-qPCR from experiment outlined in Figure 4E. Virus levels are normalized to the housekeeping gene *eef1a1l1*. Each dot is a pool of 15 fish from three independent experiments. The data are shown as the mean ± standard deviation. A one-way ANOVA was used to determine statistical significance, and multiple comparisons were corrected for using Tukey’s test. *P < 0.05, **P < 0.01, and ***P < 0.001 **** P <0.0001

### DEQ induced reduction of ZfPV1 depends on interferon signaling

DEQ treatment resulted in reduced virus levels even after removal of the compound (Figure 4B). To test the idea that DEQ primes the immune system directly through interferon signaling, we inhibited the pathway upstream using the JAK-STAT inhibitor ruxolitinib (RUX) (Figure 4E) [22], which inhibits ISG expression in zebrafish (Figure 4F-G). Importantly, we observed similar ZfPV1 levels in the RUX plus DEQ and RUX only conditions (Figure 4H), showing that the DEQ induced immunity required for reducing ZfPV1 levels cannot bypass RUX inhibition of interferon signaling.

We also performed experiments with *ifnphi1^-/-^* zebrafish, in which 30% of the protein is deleted [23]. *Ifnphi1* appears orthologous to interferon 1 alpha (IFNA1) in humans, a primary cytokine of the interferon signaling system. Despite the *ifnphi1* deletion, pretreating these animals with DEQ did not alter ZfPV1 levels (Figure S4A). While *ifnphi1*-deficient animals did show a small decrease in *isg15* and *mxa* expression in response to DEQ, these genes were still expressed greater than 5-fold higher than wildtype controls (Figure S4B-C). This result shows that expression of ISGs is not solely dependent on *ifnphi1* and points to the diversification of interferon signaling and related pathways of cellular immunity in zebrafish.

To test if other interferon cytokines are expressed or might compensate for *ifnphi1* after DEQ treatment we performed qPCR for *ifnphi2*, *ifnphi3* and *ifnphi4* (Figure S4D-G). Intriguingly, *ifnphi4* was highly expressed by some *ifnphi1^−/−^* zebrafish treated with DEQ and infected with ZfPV1 (Figure S4G). These data suggest that knock out of *ifnphi1* in the zebrafish does not completely abolish interferon signaling and expression of ISGs, which is likely compensated for by diverse inputs into the pathway. Together with the JAK-STAT inhibition experiment, these data suggest that the decrease in ZfPV1 levels in DEQ treated fish depends on interferon signaling.

### DEQ activates the interferon response through a Tlr3-Trif-Tbk1 mechanism

In addition to antibacterial activity, DEQ is known to be sequestered to mitochondria [24] where it disrupts mitochondrial membrane potential [25]. Because of this action, we hypothesized that DEQ induced damage releases DAMPs from mitochondria that can be recognized by pattern recognition receptors (PRRs) to induce interferon signaling and a sustained antiviral state (Figure 5A). To test this possibility, we knocked out several genes encoding proteins at key nodes in the interferon signaling cascade. Using CRISPR-Cas9 we disrupted *tbk1*, *sting*, *mavs*, *trif*, *tlr3*, and *tlr22* and treated the resulting F0 larvae with DEQ (Figure S5A-F). We found that disruption of *tbk1* reduced expression of ISGs, *isg15* and *mxa* (Figure 5B-C, S6A). However, we did not observe the same pattern in the *sting* F0 larvae (Figure 5B-C, S6B). Instead, we found that disruption of *sting* had no impact on ISG expression after DEQ treatment. These data suggest that while *tbk1* is required for ISG expression post DEQ treatment, *sting* is not, making it unlikely that DNA from mitochondria or other sources is the primary cue triggering immune responses.

**Figure 5.**
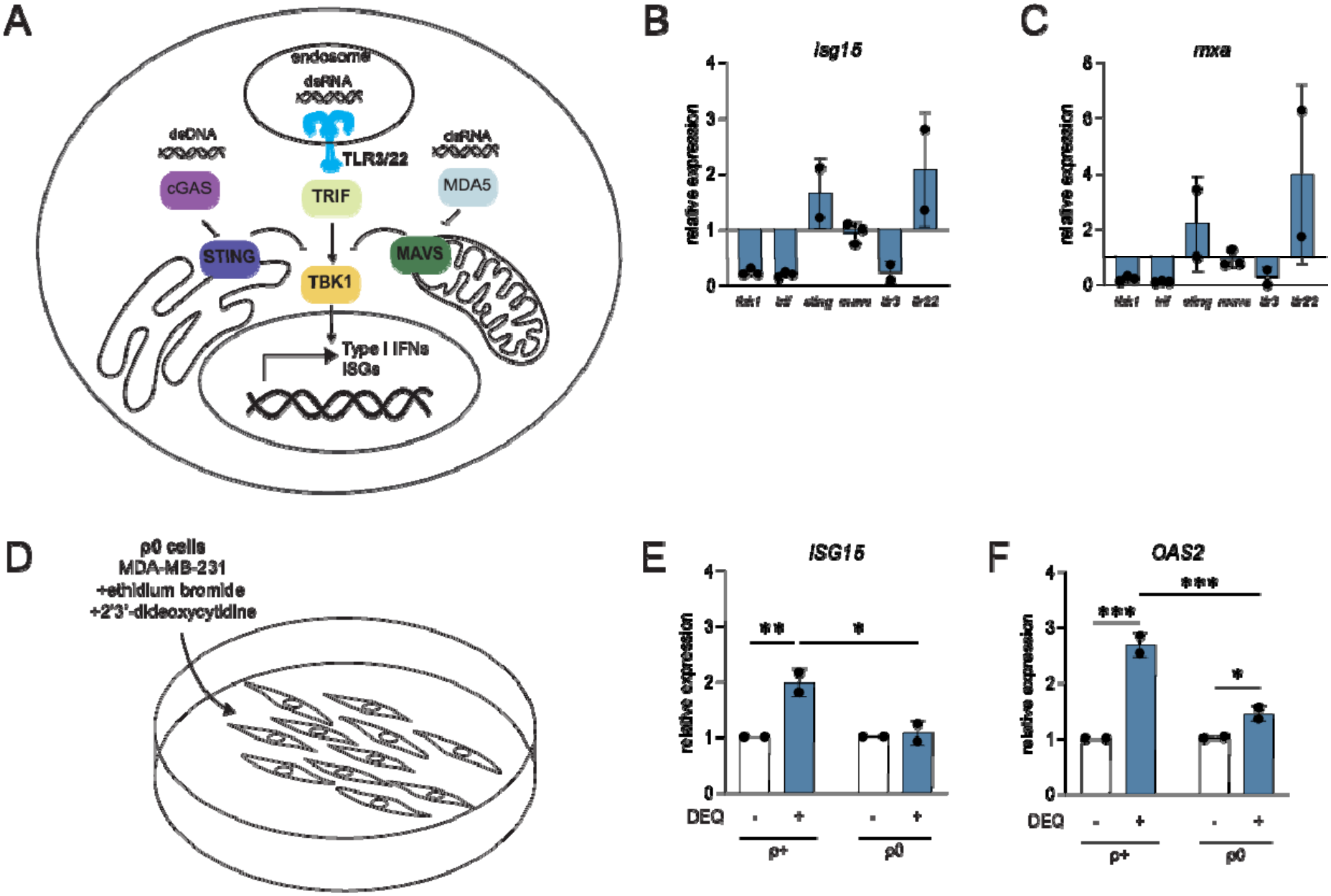
DEQ induces a type 1 interferon response through a Tlr3-Trif-Tbk1 pathway. **(A)** Pathway of nucleic acid sensing PRRs and their respective adaptor proteins. **(B, C)** Relative expression of two ISGs, *isg15* **(B)** and *mxa* **(C)** from experiments in which zebrafish embryos were injected with guide RNAs targeting *tbk1*, *sting*, *mavs*, *trif*, *tlr3*, or *tlr22*. Relative expression was calculated using the 2^-ΔΔCt^ method, where embryos injected with gRNAs and treated with DEQ are compared to uninjected clutch matched controls treated with DEQ. The housekeeping gene *eef1a1l1* was used as the control. Each dot is a pool of 15 fish representing one of two to three independent experiments. **(D)** Experimental representation of how ρ0 cells were made. **(E, F)** Relative expression of two ISGs, *ISG15* **(E)** and *OAS2* **(F)** in ρ+ and ρ0 cells treated with DEQ. Relative expression was calculated using the 2^-ΔΔCt^ method and the housekeeping gene *ACTB* was used as the control. The data represent two biological replicates and are shown as the mean ± standard deviation. A two-way ANOVA was used to determine statistical significance, and multiple comparisons were corrected for using Šídák’s test. *P < 0.05, **P < 0.01, and ***P < 0.001 **** P <0.0001.

TBK1 is the downstream kinase of two additional major adaptor proteins, MAVS (mitochondria antiviral signaling protein) and TRIF, which transduce signals from RNA binding sensors (Figure 5A). MAVS is an adaptor protein that is downstream of RIG-I and MDA5, which sense 5’-triphosphates and long double-stranded RNA, respectively. TRIF is downstream of TLR3 and TLR4, which sense dsRNA and Lipopolysaccharide (LPS), respectively. To determine if *mavs* or *trif* is required for the DEQ-induced interferon response, we disrupted these two genes individually in zebrafish embryos and treated them with DEQ. Knockout of *mavs* had no effect on ISG expression (Figure 5B-C, S6C). However, knockout of *trif* significantly reduced the expression of *isg15* and *mxa* (Figure 5B-C, S6D). These results are consistent with *Trif*-mediated signaling of type 1 interferon responses induced by DEQ.

Given potential connections between antibacterial activity of DEQ and mitochondria, we used a human cell line lacking mitochondrial nucleic acids (ρ0 cells) to further test DEQ mediated immune signaling (Figure 5D, S7A-B). We found that depleting mitochondrial DNA and RNA from cells resulted in reduced expression of ISGs, *ISG15* and 2’-5’-oligoadenylate synthetase 2 (*OAS2*) (Figure 5E-F). These data, along with the *in vivo* F0 mutant data, suggest that DEQ-induced immunity is mediated by sensing of mitochondrial nucleic acids by a PRR upstream of TRIF. We hypothesized *tlr3* or *tlr22*, a fish-specific dsRNA sensor, were required for DEQ-induced immunity. We found that while knockout of *tlr22* did not reduce DEQ-induced ISG expression, knockout of *tlr3* did, suggesting that *tlr3* is the PRR upstream of *trif* that is important for DEQ-induced immunity (Figure 5B-C, S6E-F). All together, these data suggest DEQ induces an interferon response through a dsRNA-Tlr3-Trif-Tbk1 signaling mechanism (Figure 6A).

**Figure 6.**
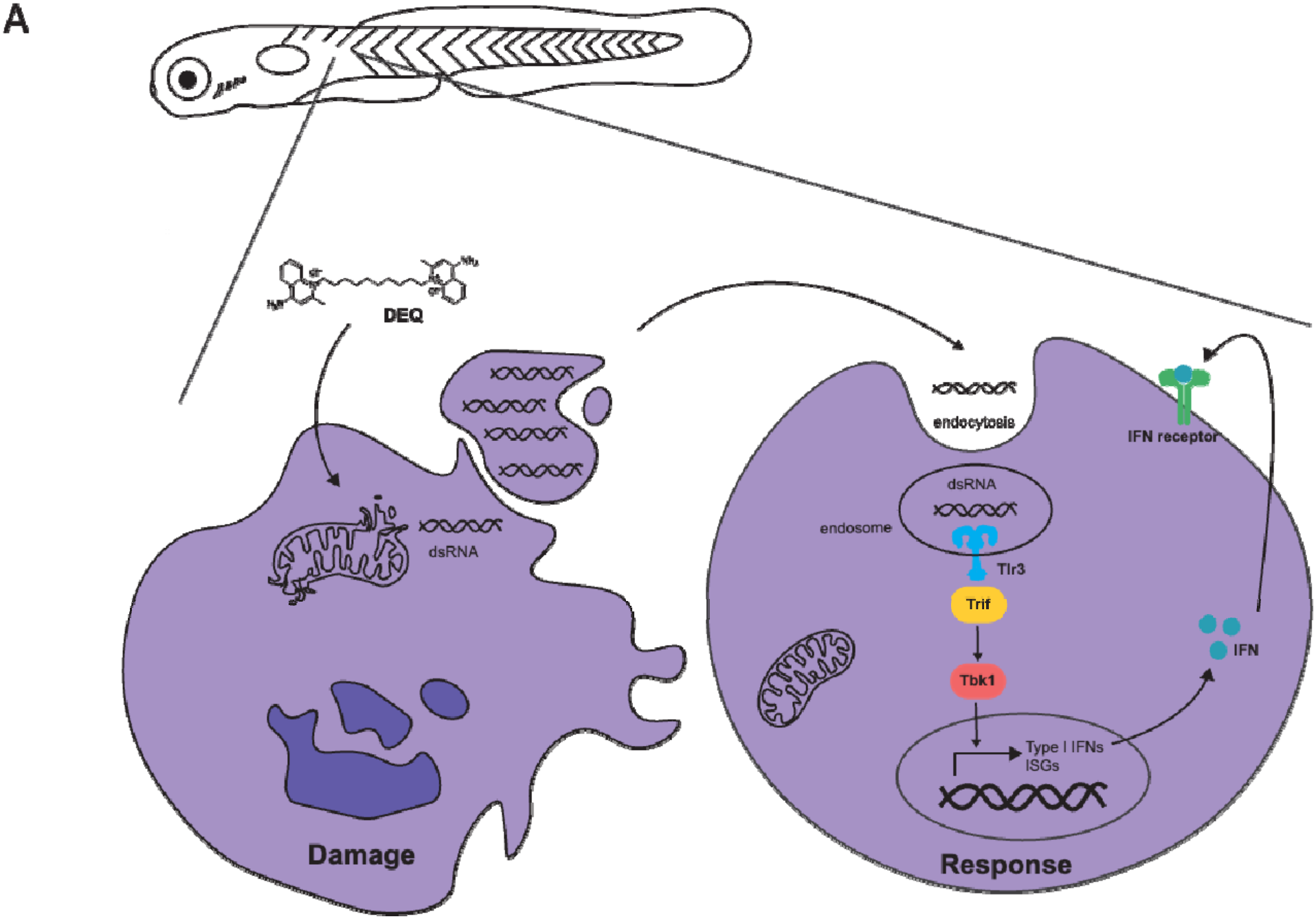
A model for DEQ induced damage and sustained immunity. Based on the data from Figure 5, we hypothesize that DEQ induces damage to cells, including mitochondria, which illicit an interferon response. Damaged mitochondria and cells release DAMPs, notably dsRNA. Extracellular dsRNA is endocytosed by other cells where it’s sensed by Tlr3 in the endosome and activates an interferon response through a Trif and Tbk1 mediated pathway.

## Discussion

Many previous high-throughput drug screens for immune-activating compounds were performed in cultured cells, which lack tissue-specific responses and cannot capture organismal-level toxicity [7–9]. One of the advantages of whole animal screens is the ability to directly compare different biological impacts across various tissue types. As noted, our discovery that DEQ induces marked increases in *isg15* expression is especially conspicuous in the skin, gut, and near lateral line neuromasts (Figure 2A). Hair cells are the sensory cells of neuromasts known to be sensitive to platinum-based chemotherapies and antibiotics, such as neomycin [26,27], which is also noted for triggering interferon signaling in mice [28]. Future work characterizing DEQ induced responses observed near lateral line neuromasts that place immune signaling in physiological context will reveal whether sensory hair cells are particularly vulnerable to combinations of cellular stress, mitochondrial damage, and cell death that contribute to immune defenses. These clear morphological patterns coupled with tools available in zebrafish will help dissect the role of hair cells and neuromasts in sustaining DEQ mediated interferon activation.

Implementing ISG-reporter transgenic fish to reveal impacts on lateral line biology illustrates the value of whole-organism drug screens. Zebrafish are particularly useful for this approach, as they produce large clutches over short generation times that are amenable to genetic manipulation [29]. While we investigated small molecules that stimulate immunity for this study, future screens could expand to other modes of immunomodulation that might ultimately be useful for tackling autoimmunity, in addition to antiviral interventions. Also, developing new transgenic lines to visualize different facets of immune responses shared in common vertebrate ancestors will lead to the discovery of new small molecules that activate other immune pathways.

For this study, strong DEQ-induced immune responses, in addition to being delayed compared to established immunostimulatory cues, are sustained for at least three days following treatment. This activity contrasts immune response kinetics of canonical PRR agonists, such as R848. While ISG expression begins to wane around two days following DEQ treatment, the ability to sustain immune response points to the possibility of balancing cell damage or deploying DAMP signals to more precisely modulate therapeutic interferon responses.

Previous work demonstrated a role of TLR3-dependent interferon signaling in response to topical antibiotic treatment in mice [28]. This work and related studies propose that aminoglycosides bind to mitochondrial ribosomal RNA [30,31], which may activate TLR3 in the endosome [28]. Interestingly, DEQ is known to be sequestered to the mitochondria, which is consistent with DEQ triggering Tlr3 signaling in a similar fashion. Alternatively, other work in zebrafish proposed that damaged cells release RNA activating Tlr3 and Tlr22 during injury [32]. In contrast to these results, our data support a role for Tlr3, but not Tlr22, which suggests cell or tissue specificity for these PRRs. Together, these studies point to at least two possible mechanisms for DEQ-induced Tlr3 activation involving the release and sensing of mitochondrial nucleic acids.

These findings identify DEQ as a potent inducer of interferon signaling that reduces virus levels *in vivo* and reveals a primary role for Tlr3, Trif, and Tbk1 in transducing a robust immune response. While we did not confirm the trigger of Tlr3 *in vivo*, the *in vitro* data suggest that cellular stress and damage may lead to activation of innate immune sensing pathways through mitochondrial dsRNA. More broadly, this study demonstrates the value of whole animal drug screening for uncovering previously unidentified immunomodulatory activities of known compounds. This approach provides a powerful strategy for identifying small molecules and using a versatile whole animal system to better understand impacts on complex biological processes.

## Methods

### Zebrafish care and husbandry

Zebrafish (*Danio rerio*) were maintained in accordance with approved institutional protocols under the supervision of the Institutional Animal Care and Use Committee (IACUC) of the University of Utah, which is fully accredited by the AAALAC. Wild-type zebrafish were from the Tübingen (Tüb) strain. Adult zebrafish were maintained under standard conditions and kept on a light-dark cycle of 14 hours in light and 10 hours in dark at 27C. Embryos were collected following natural spawning and reared at 28.5C in E3 embryo medium (5 mM NaCl, 0.17 mM KCl, 0.33 mM CaCl2, 0.33 mM MgSO4), which was prepared from an autoclaved stock solution. Embryos and larvae were reared in sterile plastic disposable 100mm x 20mm Petri dishes (Fisherbrand).

For all experiments in this manuscript, zebrafish embryos were bleached and chemically dechorionated. Embryos were bleached at 24 hpf in 30 ppm sodium hypochlorite solutions diluted from 10%–15% concentrates (Millipore Sigma). Bleaching was performed by immersing embryos in two bleach baths for 5 minutes each interspersed with two deionized water baths for 5 minutes each, followed with two E3 baths for 5 minutes each. Bleached embryos were transferred to new Petri dishes with fresh E3 and were dechorionated by adding 30 mg/mL Pronase (Sigma-Aldrich) for a final concentration of 2 mg/mL for 5 minutes. Dechorionated embryos were washed five times with E3 media and reared in 60mL of fresh media.

Zebrafish harboring mutations in *ifnphi1* were a gift from Jamie Gagnon’s lab at the University of Utah.

### Generation of transgenic zebrafish

Tg(*isg15*:GFP, *crystallin*:mCherry) fish were generated with the Tol2kit [33]. Using the Gateway construct p5e-isg15p made in this paper [12], along with following the Gateway constructs: pME-eGFP, p3e-polyA, and pDESTtol2pACrymCherry (gifts from Kristen Kwan’s lab at the University of Utah), we created a plasmid containing eGFP under the control of the *isg15* promoter and mCherry under the control of the *crystallin* promoter. 30 pg of the plasmid along with 25 pg of transposase RNA was injected in Tüb embryos at the one-cell stage. This line was backcrossed to the Tüb line three times before experiments for the study were conducted.

### Generating F0 mutant zebrafish

CRISPR-Cas9 gene editing was used to generate F0 zebrafish with targeted disruption of immune genes (*tbk1*, *sting*, *mavs*, *trif, tlr3, tlr22*). Three to four guide RNAs (gRNAs) targeting the coding regions of each gene were designed and ordered from Integrated DNA Technologies (IDT). gRNAs (200-500 ng/uL; 2uL) were pooled at equal concentrations and mixed with Spy Cas9 (New England Biolabs; 1-2 uL), phenol red (1 uL), and KCl (1 uL). 1 nL of this mixture was injected into wildtype embryos at the one-cell stage. F0 larvae were subsequently used in experiments shown in Figure 5.

To assess CRISPR-Cas9-mediated gene disruption, genomic DNA was isolated from F0 larvae, and the region surrounding the target sites was PCR amplified and sequenced using amplicon sequencing (Plasmidsaurus) with the exception of *tbk1*, which was assessed by gel electrophoresis. Gene disruption was measured after amplicon sequencing using CRISPRLungo [34]. gRNA and primer sequences are provided in Table S1.

### Prestwick Chemical library and high-throughput screening

Transgenic animals were identified by screening for mCherry expression in the zebrafish lens using a stereo microscope. They were then transferred to 96 well plates in HEPES-buffered E3 (5 mM NaCl, 0.17 mM KCl, 0.33 mM CaCl_2_, 0.33 mM MgSO_4_, 10 mM HEPES) and compounds from the Prestwick Chemical Library were added to the wells. All compounds were tested at a concentration of 10 µM. After 24 hours of incubation, animals were anesthetized with Syncaine (Syndel) and assessed for eGFP expression using the same stereo microscope. Positive hits were called if they met the following criteria: 5 of 15 animals were GFP+ and there was at least 1 GFP+ animal in each well tested for that compound. DMSO and R848 (Invivogen) were used as negative and positive controls, respectively.

### Microscopy

Transgenic animals were identified by screening for mCherry expression in the lens using a stereo microscope. For imaging, animals were anesthetized using buffered Syncaine (Syndel) at a final concentration of 200 µg/mL and mounted in 1% low melt agarose (Lonza). Animals were imaged using a ZEISS LSM 980 confocal microscope (ZEISS) with a 10X objective. All images within a single figure were collected on the same day using the same laser power, gain, and exposure.

### RNA extraction, cDNA synthesis, and qPCR

RNA was isolated using TRIzol (Invitrogen). cDNA was synthesized using the Maxima First Strand cDNA Synthesis Kit (ThermoScientific) following the manufacturer’s extraction. Reverse transcription quantitative qPCR (RT-qPCR) was performed using PowerUp SYBR Green

(Applied Biosystems) and ThermoFisher QuantStudio 3 and 5. Samples were normalized to *elfa*. Primer sequences are included in Table S1.

### ZfPV1 infection

To harvest zebrafish picornavirus 1 (ZfPV1), we dissected and homogenized intestines from adult zebrafish using methods from this paper[12]. At 6 dpf, zebrafish larvae were infected with 2.5×10^6^ genome copies per 15 fish. Fresh E3 was provided twice daily, and larvae were fed twice daily with rotifers starting at 5 dpf.

### Bulk RNA-sequencing

Embryos were bleached as described above. At 6 dpf, larvae were incubated with HEPES E3 containing 1% DMSO (vehicle), 10 µM R848, or 10 µM DEQ. After 4 hours, the drug containing E3 was washed out 3X and was replaced with fresh E3. Larvae were harvested in TRIzol at 12 and 48 hpt. 15 larvae were pooled for each condition and timepoint. Three replicates were harvested for each condition/timepoint combination. RNA was obtained by performing a TRIzol-chloroform extraction and then using the RNA Clean and Concentrate kit with DNase treatment.

RNA sequencing was performed by the High Throughput Genomics Shared Resource at the University of Utah. RNA quality was assessed by RNA ScreenTape assay (Agilent Technologies) yield RIN scores ≥ 9.5. Libraries were prepared using the NovaSeq X Series 10B Reagent kit and the Next Ultra II Directional RNA Library Prep with rRNA Depletion Kit for Zebrafish (New England Biolabs). Sequencing was performed on the Illumina NovaSeq X with 150 x 150 paired end sequencing. Raw read data are available through the National Center for Biotechnology Informatics (NCBI) Sequence Read Archive (SRA) under BioProject accession number PRJNA1560954.

### Differential gene expression analysis

Transcript abundance was quantified from FASTQ files using Kallisto (version 0.51.1) [35]. A Kallisto index was generated from the *Danio rerio* reference transcriptome, and transcript abundance was estimated using the quant function. Raw sequencing reads were assessed for sequence quality using FastQC (version 0.12.1). Transcript identifiers were annotated using *Danio rerio* transcript annotations obtained from the Ensembl BioMart database through the *biomaRt* R package and the *Danio rerio* gene dataset (drerio_gene_ensembl). Transcript-level abundance estimates were imported into R and summarized at the gene level using the *tximport* package with length-scaled TPMs (countsFromAbundance = “lengthScaledTPM”). Differential gene expression analysis was performed using the *limma* package (version 3.64.3). Gene ontology (GO) enrichment analysis was performed using g 2 (version 0.2.4).

### Generating ρ0 cells

To generate cells deficient in mitochondrial DNA, MDA-MB-231 (ATCC, HTB-26) were cultured for 10 days in a mtDNA depletion medium containing ethidium bromide (EtBr) and 2’3’-dideoxycytidine (ddC) [36,37]. The depletion media contained high glucose DMEM (Gibco, 11965092) supplemented with 10% fetal bovine serum (FBS; Gibco, A5256701), 50 ng/mL EtBr (Invitrogen, 15585011), 200 μM ddC (Sigma-Aldrich, D5782), 1 mM sodium pyruvate (Gibco, 11360070), and 50 μg/mL uridine (Sigma-Aldrich, U3750). Cells were washed with 1x DPBS (Gibco, 14190144) and supplied with fresh mtDNA depletion media every 2-3 days. After the 10-day depletion phase, cells were maintained and passaged in high glucose DMEM supplemented with 10% FBS, 1 mM sodium pyruvate, and 50 μg/mL uridine to support their survival, metabolism, and growth.

## Acknowledgements

We thank Keir Balla for help generating the Tg(*isg15*:GFP, *crystallin:*mCherry) fish; Kristen Kwan and her lab for sharing Tol2 transgenesis reagents; Alexis Schmid and Jamie Gagnon for sharing the *ifnphi1* mutants; Claire Tobin for feedback on experiments using ruxolitinib; Tejia Zhang and Randall Peterson for sharing the Prestwick Chemical Library and feedback on the drug screen workflow; and Katie Deets and Ian Boys for critical feedback on the manuscript. We thank the University of Utah Health Sciences Core Facilities for zebrafish husbandry and the Huntsman Cancer Institute High-Throughput Genomics Shared Resource for library preps and sequencing. This work was supported by a predoctoral training grant awarded by the National Institutes of Health to HJY (5T32GM141848-03). NCE is an investigator of the Howard Hughes Medical Institute.

## Author Contributions

Conceptualization, HJY and NCE; Investigation HJY, NWH, NB, and AJJ; Data Analysis HJY; Visualization HJY; Writing HJY and NCE; Review and Editing all authors; Supervision MRJ and NCE; Funding HJY and NCE. The authors declare no competing interests.

---

**Figure S1.**
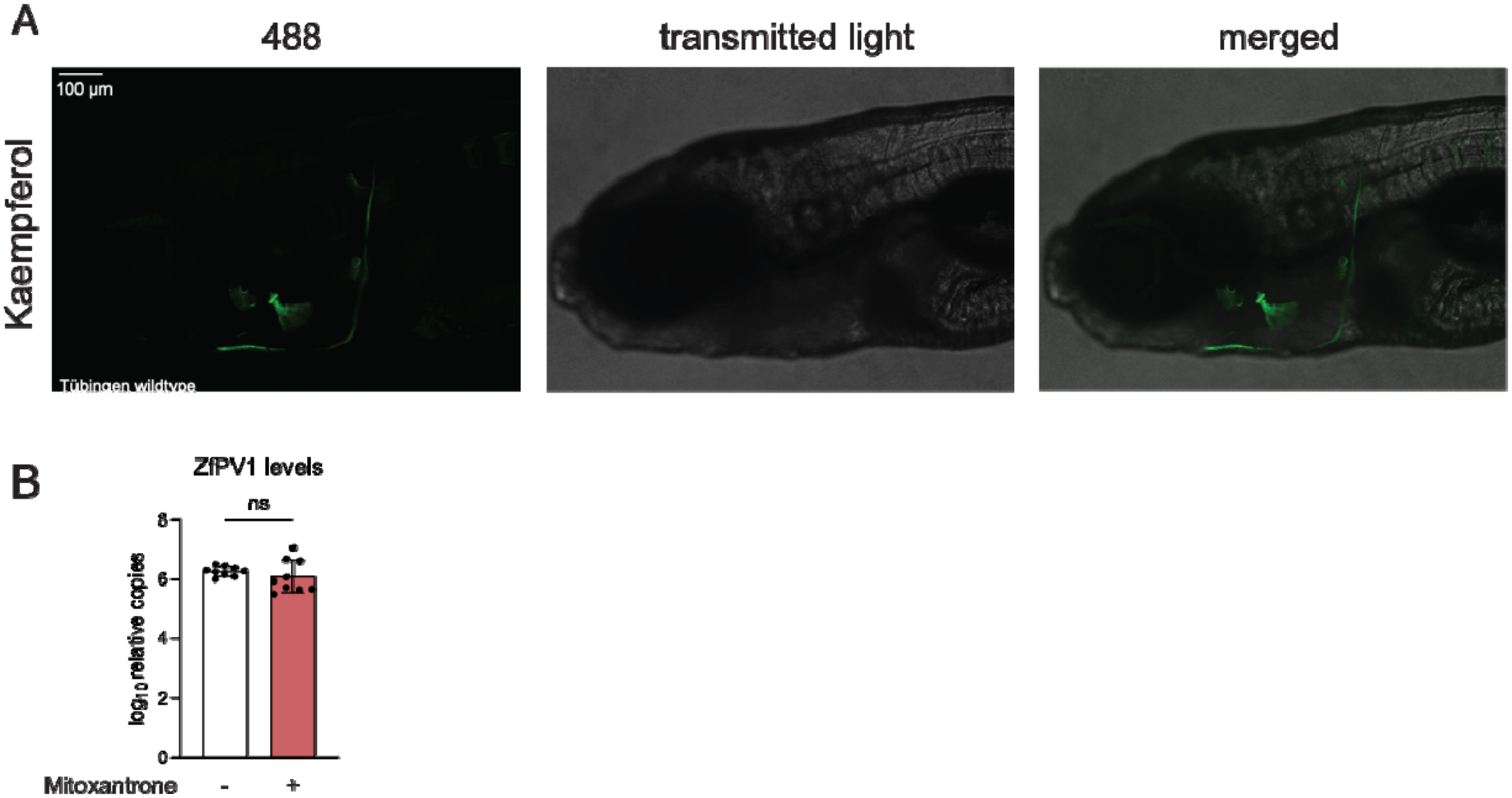
Potential hits from initial screen. Kaempferol is a natural flavonoid that autofluoresces in blue light. **(A)** Fish were imaged live using a ZEISS LSM 980 24 hpt. Scale bar is 100 µm. Representative image from 3 biological replicates. **(B)** ZfPV1 levels quantified using a standard curve in RT-qPCR. Virus levels are normalized to the housekeeping gene *eef1a1l1*. Each dot is a pool of 15 fish and represents one of three replicates from three independent experiments. The data are shown as the mean ± standard deviation. An unpaired T test was used to determine statistical significance.

**Figure S2.**
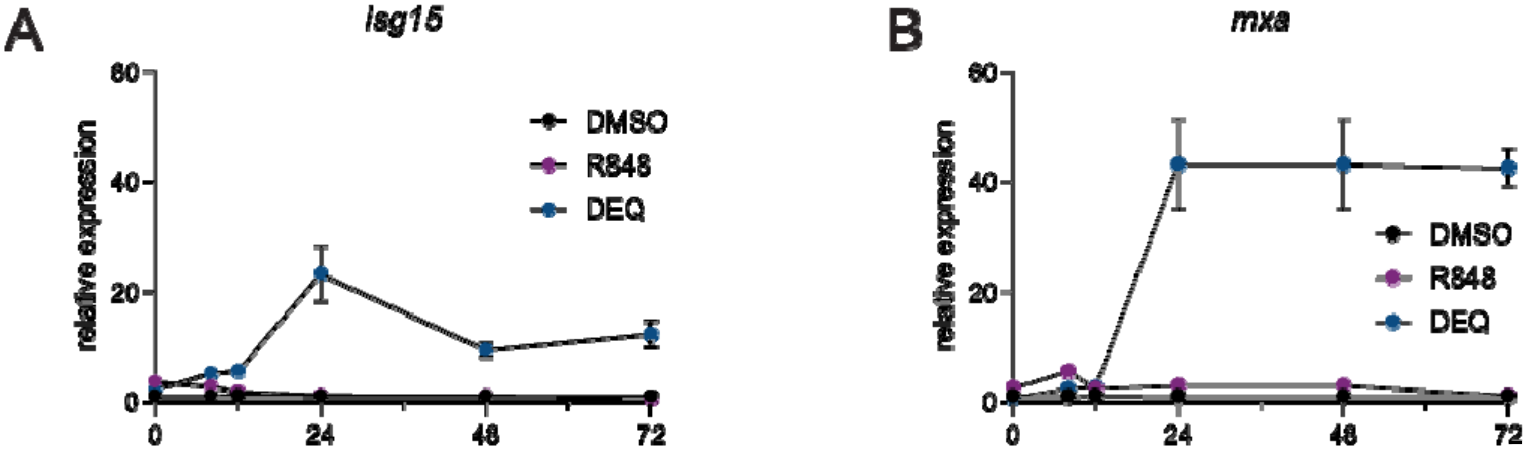
Replicate of kinetic experiment. **(A, B)** Time course experiment in which zebrafish were harvested at 0, 12, 24, 48, and 72 hpt. Relative expression of two ISGs, *isg15* **(A)** and *mxa* **(B)** Relative expression was calculated using the 2^-ΔΔCt^ method and the housekeeping gene *eef1a1l1* was used as the control. Each dot represents the mean of three individual pools of 15 fish. The data are shown as the mean ± standard deviation.

**Figure S3.**
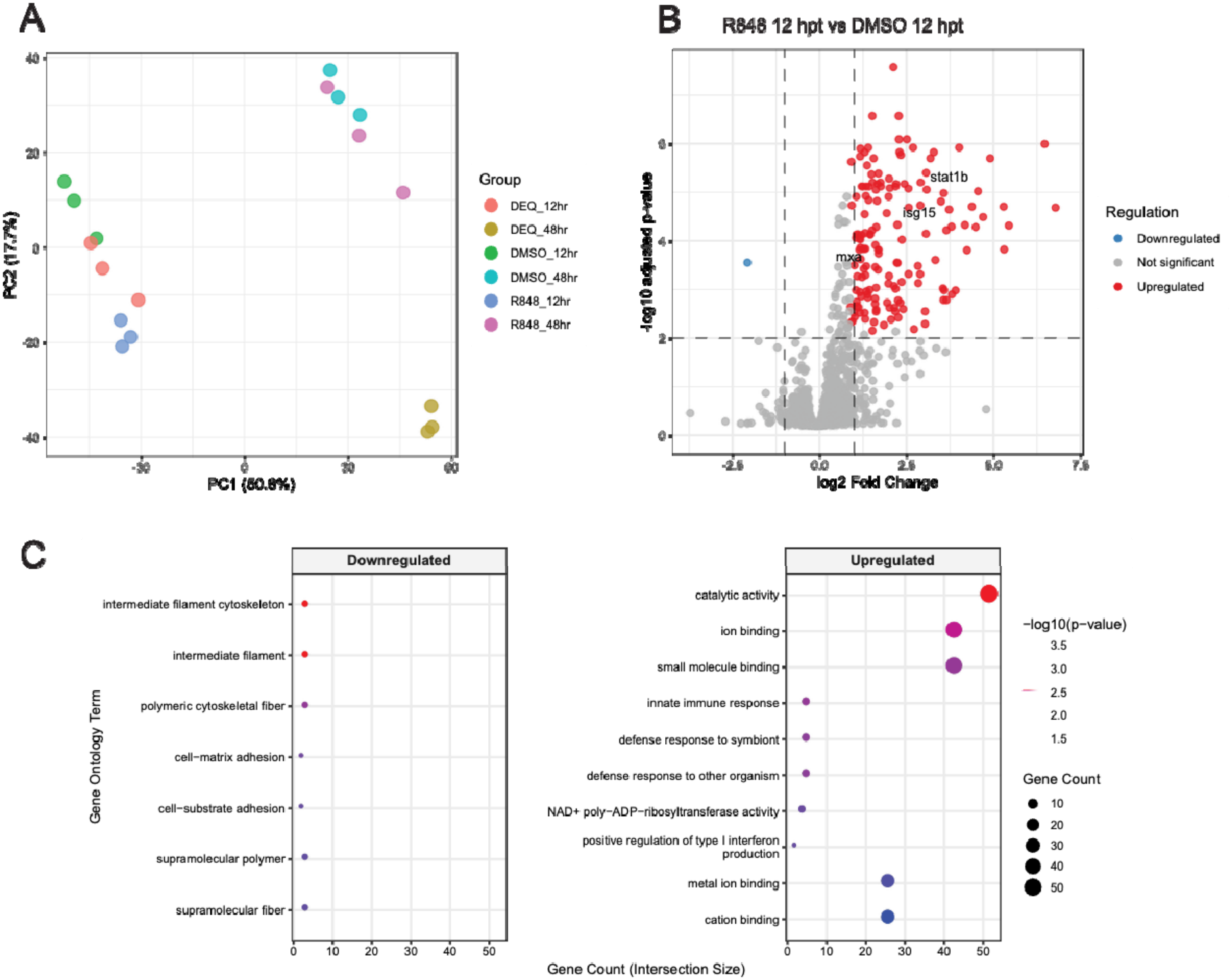
Bulk RNA-sequencing supplemental data. **(A)** PCA plot of the different conditions and timepoints in the bulk RNA-sequencing experiment **(B)** Volcano plot highlighting the upregulated genes in the R848 12 hpt condition versus the DMSO 12 hpt condition **(C)** Enriched GO terms in the DEQ 48 hpt treated samples compared to R848 12 hpt treated samples. The y-axis shows the top enriched GO terms GO term analysis comparing 48 hpt and the x-axis represents the Gene Count. Dot size corresponds to the number of genes annotated to each term and the color gradient indicates statistical significance based on adjusted p-values determined using the g:SCS (Set Counts and Sizes) multiple testing correction method in g:Profiler (adjusted *p* < 0.05).

**Figure S4.**
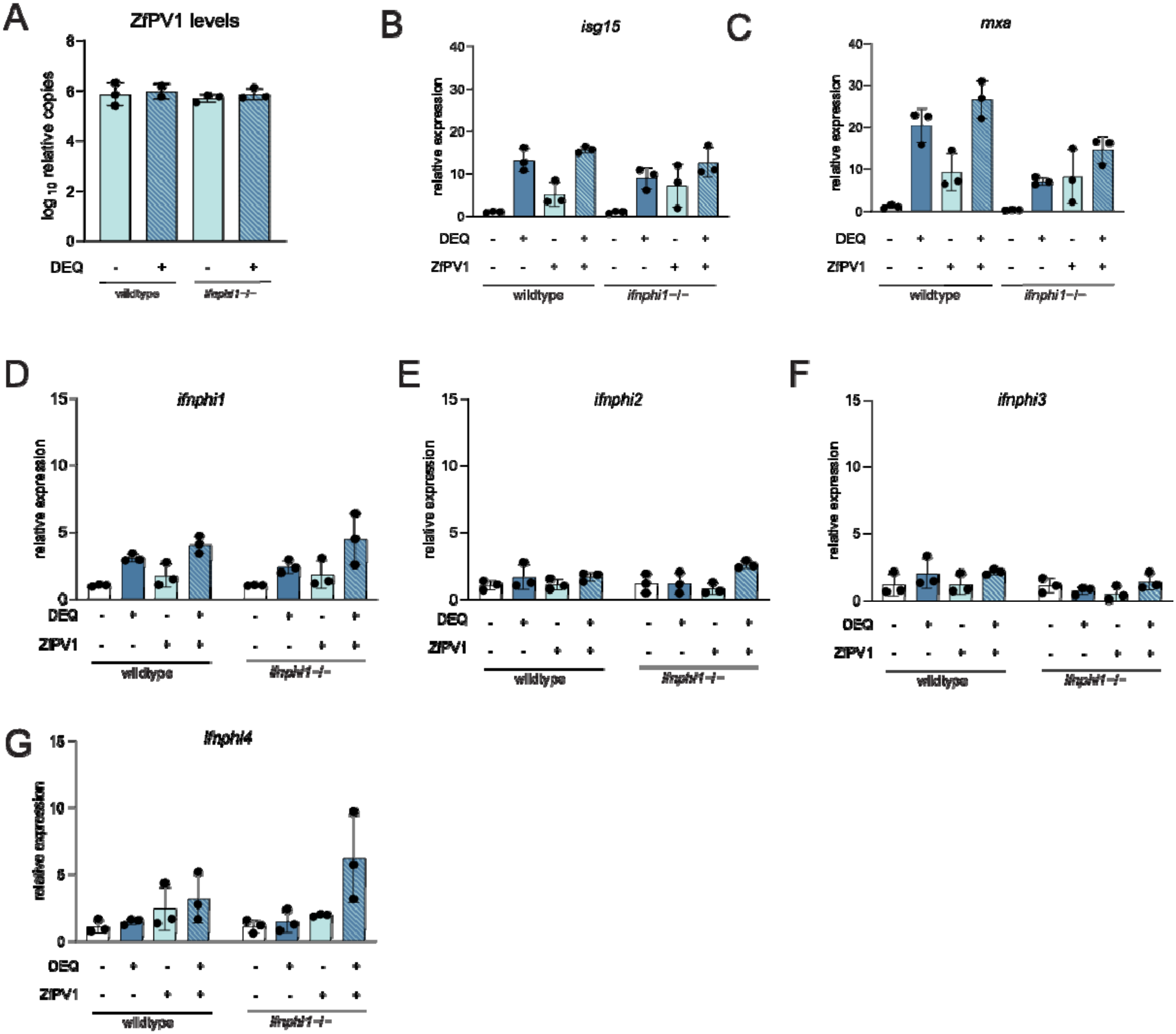
*ifnphi1^-/-^* mutants do not have reduced ISG expression. **(A)** ZfPV1 levels quantified using a standard curve in RT-qPCR. Virus levels were normalized to the housekeeping gene *eef1a1l1*. **(B-G)** Relative expression of **(B)** *isg15*, **(C)** *mxa*, **(D)** *ifnphi1*, **(E)** *ifnphi2*, **(F)** *ifnphi3*, and **(G)** *ifnphi4*. Relative expression was calculated using the 2^-ΔΔCt^ method and the housekeeping gene *eef1a1l1* was used as the control. Each dot is a pool of 15 fish and represents one three replicates from one experiment. The data are shown as the mean ± standard deviation.

**Figure S5.**
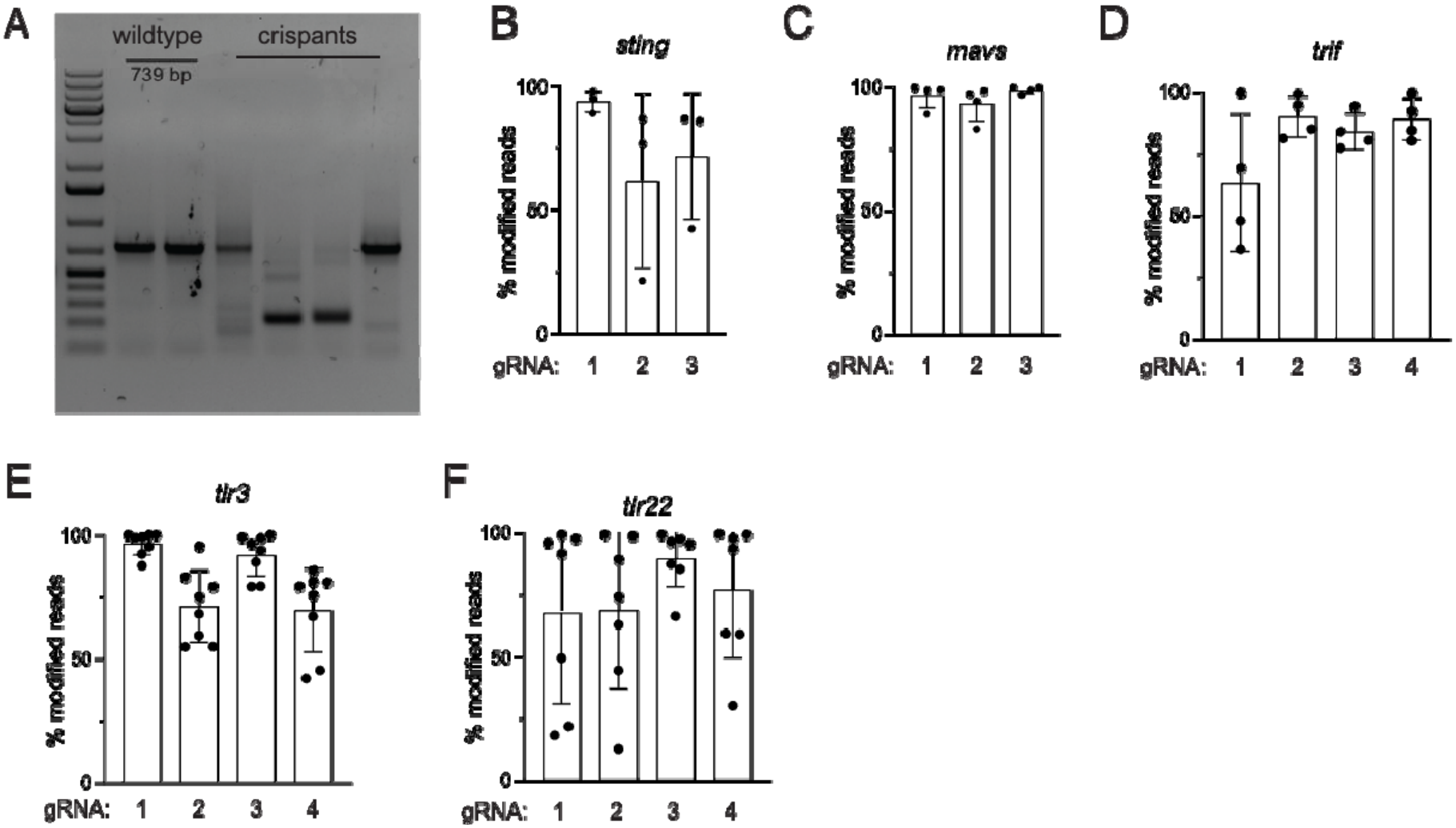
Embryos injected with gRNAs and Cas9 have disruptions in the targeted genes. **(A)** Gel electrophoresis of amplified gDNA surrounding the CRISPR target sites of *tbk1*. Percent of modified reads for each gRNA measured by amplicon sequencing and CRISPRLungo [34] for *sting* **(B)**, *mavs* **(C)**, *trif* **(D)**, *tlr3* **(E)**, and *tlr22* **(F)**.

**Figure S6.**
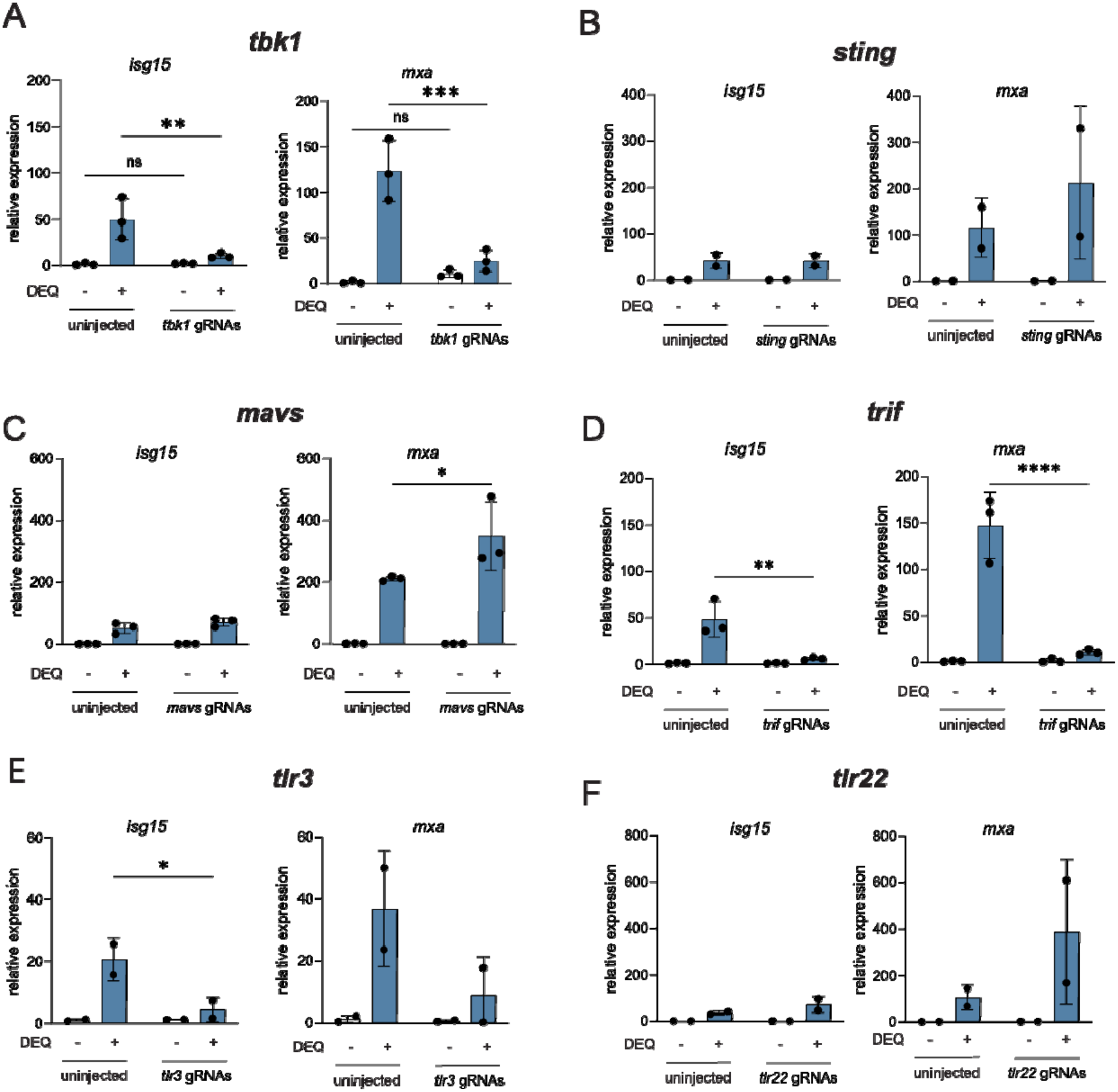
DEQ induces a type 1 interferon response through a Tlr3-Trif-Tbk1 pathway. **(A-F)** Relative expression of two ISGs, *isg15* and *mxa* from experiments in which zebrafish embryos were injected with guide RNAs targeting *tbk1* **(B)**, *sting* **(C)**, *mavs* **(D)**, *trif* **(E)**, *tlr3* **(E)**, and *tlr22* **(F)**. Relative expression was calculated using the 2^-ΔΔCt^ method and the housekeeping gene *eef1a1l1* was used as the control. Each dot is a pool of 15 fish and represents one of three independent experiments. The data are shown as the mean ± standard deviation. A two-way ANOVA was used to determine statistical significance, and multiple comparisons were corrected for using Šídák’s test.

**Figure S7.**
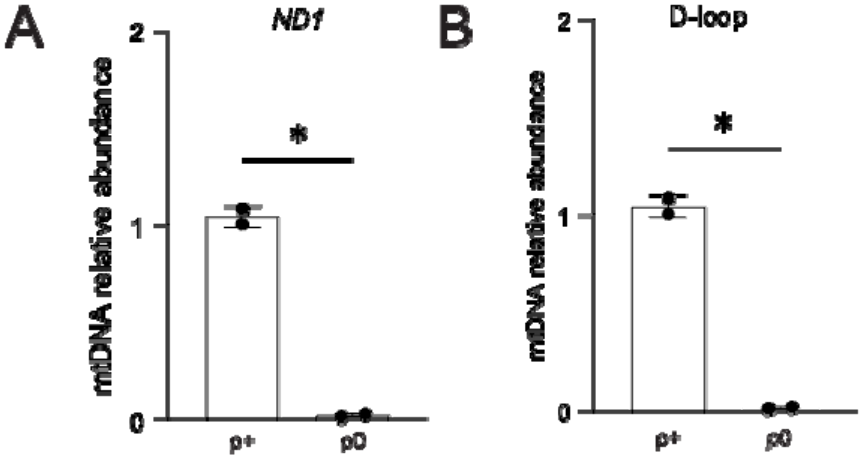
ρ0 cells do not contain mitochondrial DNA. **(A, B)** Relative quantification of mitochondrial DNA, **(A)** ND-1 gene and **(B)** D-loop in ρ+ and ρ0 cells by qPCR. The relative abundance of mitochondrial genes was normalized to the nuclear target gene ribosomal protein lateral stalk subunit P0 (RPLP0). The data represent two biological replicates and are shown as the mean ± standard deviation. A paired T test was used to determine statistical significance. *P < 0.05.

**Table S1.**
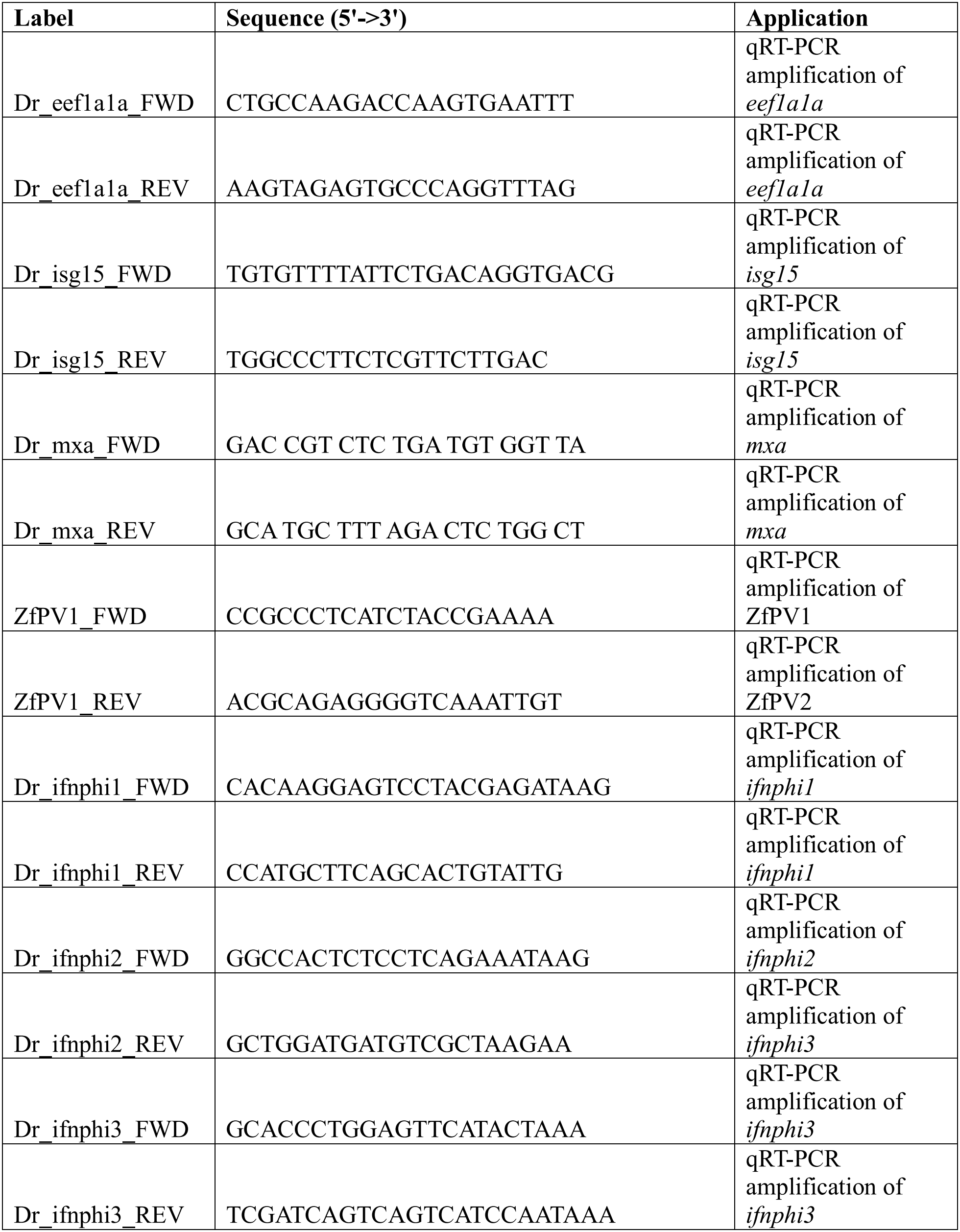
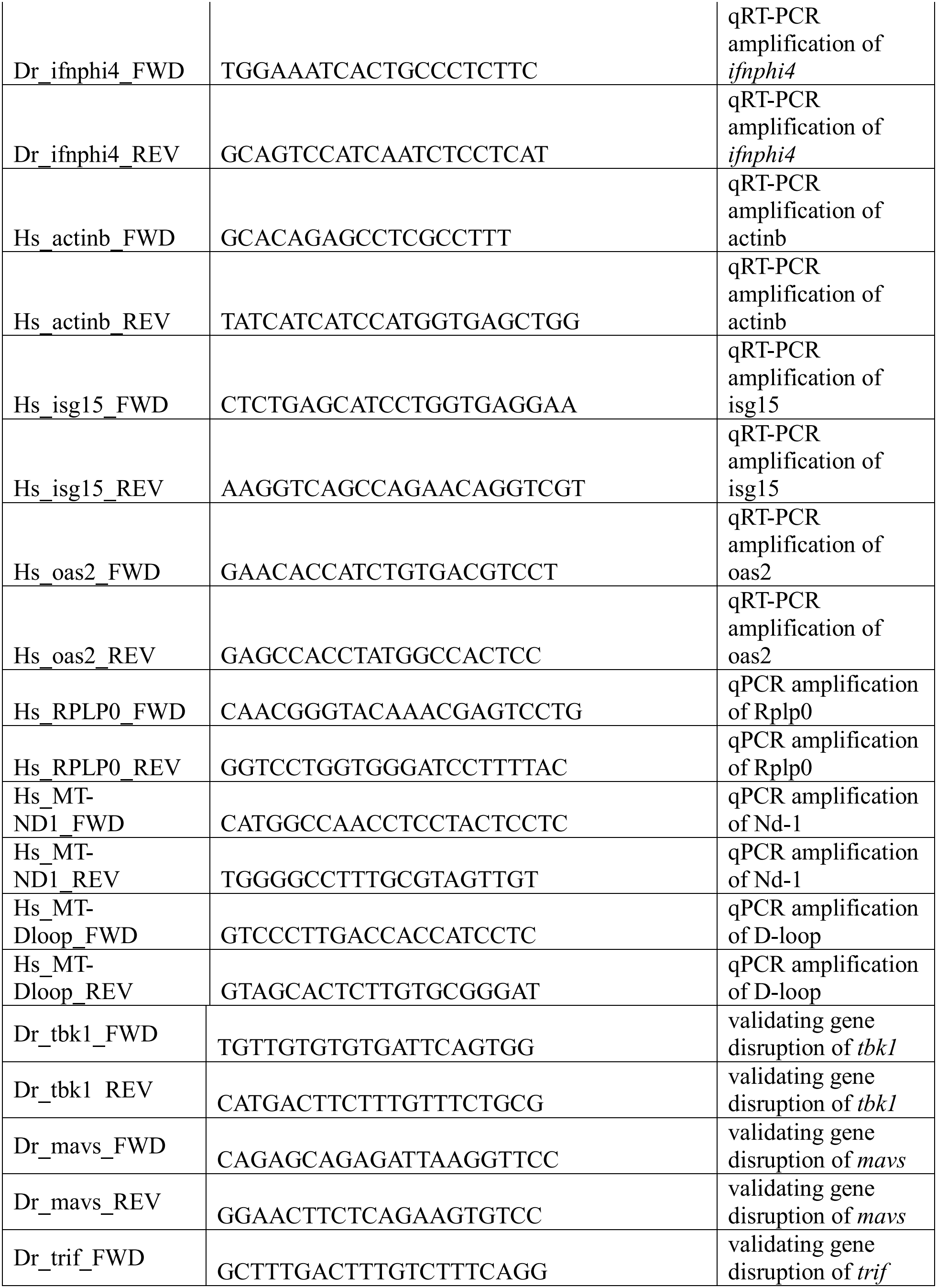
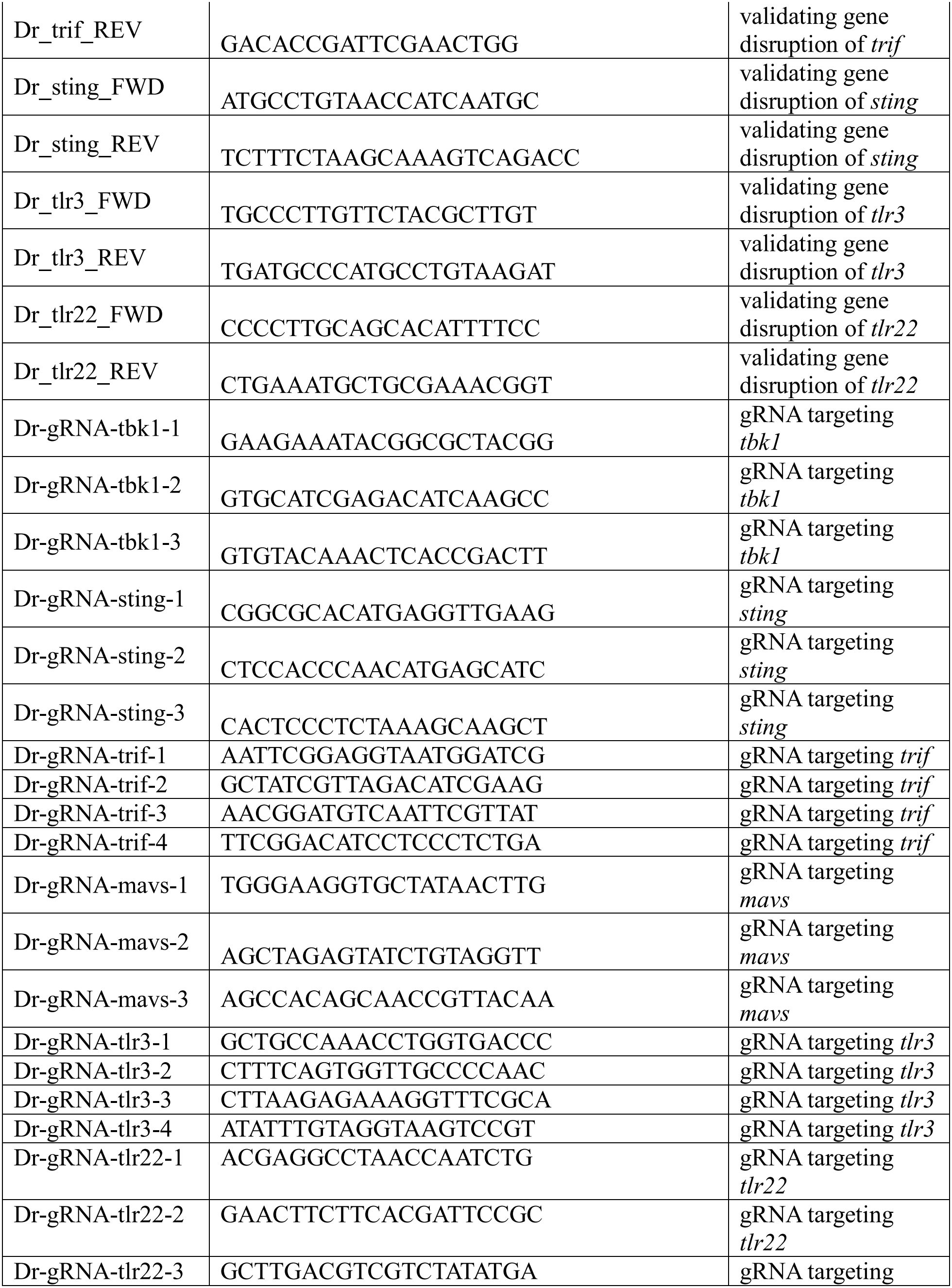
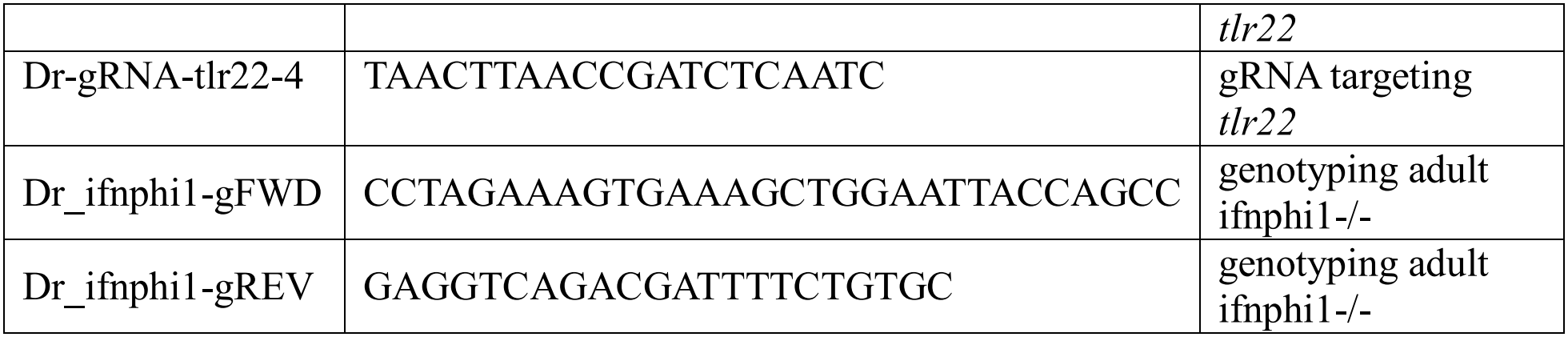
Oligos used in this study.

